# Fractionation of heterocysts and vegetative cells of multicellular cyanobacteria by flow cytometry

**DOI:** 10.64898/2026.12.11.773475

**Authors:** Marc Broghammer, Florian Schattenberg, Manuel Brenes-Alvarez, Wolfgang R. Hess, Susann Müller, Gorkhmaz Abbaszade

## Abstract

Cyanobacteria of the order Nostocales typically grow in the form of multicellular filaments. In these filaments, different, specialized cell types cooperate. Vegetative cells perform oxygenic photosynthesis, while heterocysts are differentiated cells for the fixation of dinitrogen gas, N_2_. The formation, maintenance and cooperation of these cell types is governed by an extensive network of regulatory and metabolic interactions. Therefore, the separation and fractionation of distinct cell populations is of great interest to further advance the characterization of these cells. Here we cultivated *Nostoc* sp. PCC 7120, a widely used model strain, in the absence of sources of combined nitrogen triggering the differentiation of heterocysts. Following disintegration of cell filaments by ultrasonic power, cells were subjected to flow cytometry. The use of a P*_nsiR1.6_*-*gfpmut2* reporter strain allowed us to track the induction of heterocyst differentiation from an early stage. The flow cytometry profiles revealed not only vegetative cells and heterocysts, but additionally a cluster of still chlorophyll-containing cells with strong green *gfp* fluorescence appearing after 10 h of nitrogen deprivation, which we interpreted as proheterocysts. Moreover, we detected the existence of two distinct heterocyst subpopulations with low and very low red autofluorescence, while finally a cluster of larger cells, devoid of any pigments, arose. These results indicate the existence of several cell types or subtypes in these cyanobacteria and that cell sorting by flow cytometry can be used for their better characterization.

## INTRODUCTION

Nostocales cyanobacteria grow in characteristic trichomes that exhibit all hallmarks of multicellularity: cell-cell adhesion, cell-cell communication through gated septal junctions (Weiss et al., 2019) and cell differentiation (Flores & Herrero, 2010). Heterocysts are specialized for the fixation of dinitrogen (N_2_) gas using the enzyme nitrogenase, while in adjoining vegetative cells oxygenic photosynthesis and carbon fixation take place. Biological N_2_ fixation adds about 2.03 x 10^8^ tons of nitrogen to the biosphere annually, and is therefore of considerable importance for agricultural productivity and the environment (Fowler et al., 2013). Heterocystous cyanobacteria provide a large fraction of this biologically fixed N_2_. These cyanobacteria grow in long, multicellular filaments. In response to the deprivation of combined nitrogen sources in the environment, they differentiate a particular cell type, called a heterocyst, during a time course of ∼ 24 h (Flores & Herrero, 2010; Haselkorn, 1978; Zeng & Zhang, 2022). Cells undergoing the developmental process at an early stage are called proheterocysts (Bradley & Carr, 1976). However, as they are intermediates between vegetative, photosynthetically active, cells and heterocysts, proheterocysts are a developmental description rather than a sharply defined, universally standardized cell type. But at ∼ 8 h after initiation, the developmental process becomes irreversible, called the commitment point (Videau et al., 2016). After maturation, the heterocysts host the N_2_-fixing nitrogenase complex and occur in a semiregular pattern along the filament, at about every 10^th^ to 12^th^ cell. The formation, maintenance and cooperation between vegetative cells and heterocysts is governed by an extensive network of regulatory and metabolic interactions (reviewed by (Flores et al., 2019; Zeng & Zhang, 2022)). Due to the early development of genetic tools and genome sequencing (Kaneko et al., 2001; Muro-Pastor & Hess, 2012; Wolk et al., 1984) *Nostoc* sp. PCC 7120 (synonymous with *Anabaena* sp. strain PCC 7120) became a versatile model species for research on heterocyst differentiation. This strain is from here on called *Nostoc* 7120.

The higher physical integrity of mature heterocysts provided by their additional envelopes have been used for the design of multiple protocols for the isolation of those specialized cells in heterocyst-forming cyanobacterial filaments (Ermakova & Allahverdiyeva, 2015; Haselkorn, 1978). These protocols have been successfully used with the objective of measuring N_2_ fixation by nitrogenase (Peterson & Wolk, 1978; Tel-Or & Stewart, 1977; Volgusheva et al., 2019), or for investigating their respective transcriptomes using microarrays (Park et al., 2013). Flow cytometry has been also used for the characterization of *Nostoc* cells (Azevedo et al., 2012; Sakr et al., 2006). However, due to the similarities in morphology between vegetative cells and proheterocysts, these subtypes are challenging to separate from each other. Here, we have used gentle filament disruption and flow cytometry in a nitrogen starvation time course experiment to characterize *Nostoc* 7120 cells of a P*_nsiR1.6_*-*gfpmut2* reporter strain exhibiting green fluorescence expression under control of the P*_nsiR1.6_* promoter, an early marker for the beginning heterocyst formation (Muro-Pastor, 2014). The results suggest the presence of additional cell types or subtypes in these cyanobacteria that can be differentiated, proportionally quantified, and sorted by flow cytometry.

## RESULTS

### Establishment of a mild homogenization protocol for ultrasonic fragmentation of trichomes

There are multiple protocols for the isolation of mature heterocysts from trichomes at the expense of the vegetative cell population (Ermakova & Allahverdiyeva, 2015; Haselkorn, 1978), but the simultaneous preparation of physiologically intact individual vegetative cells and heterocysts requires a more subtle processing. Our experimental set-up aimed at the separation of vegetative cells from heterocysts by sonication, suitable for cell sorting by flow cytometry **(Figure 1)**, and the use of a storage buffer that preserves key morphological features as judged by chlorophyll autofluorescence and light microscopy **(Figure 2).**

**Figure 1.**
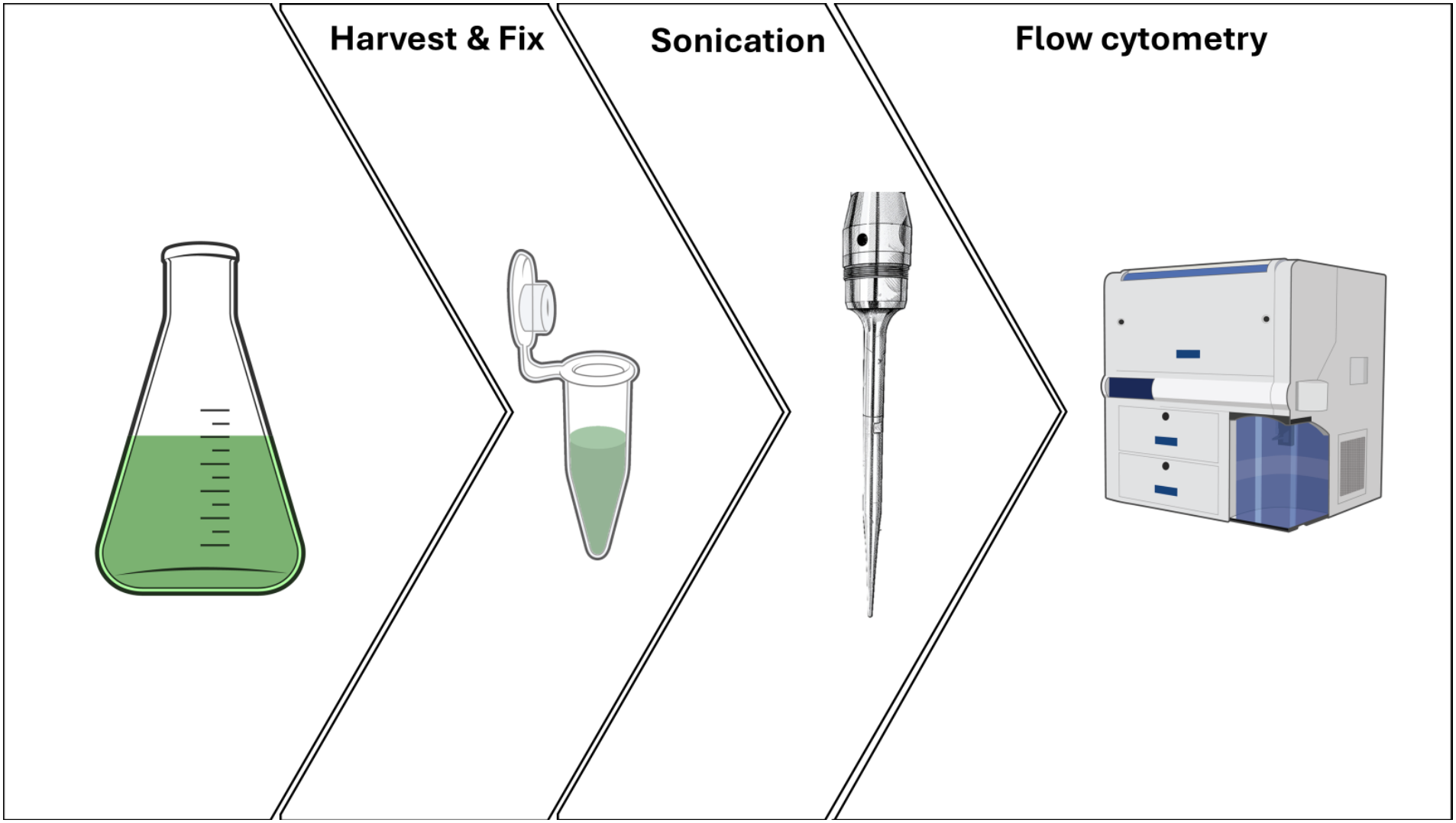
Experimental set-up. Cultures of *Nostoc* 7120 were grown in BG11 or BG11_0_ medium. Cells were collected by centrifugation and the resulting pellet was resuspended in RNA*later*, followed by storage at 4 °C. Individual cells were then released from the filaments by mild sonication in a 20 % duty cycle in a Branson Sonifier 25 at 200 W, twice for 12 s, filtered through 50 μm CellTrics mesh filter and subjected to flow cytometric analysis and cell sorting. The figure was created with elements from Biorender.com.

**Figure 2.**
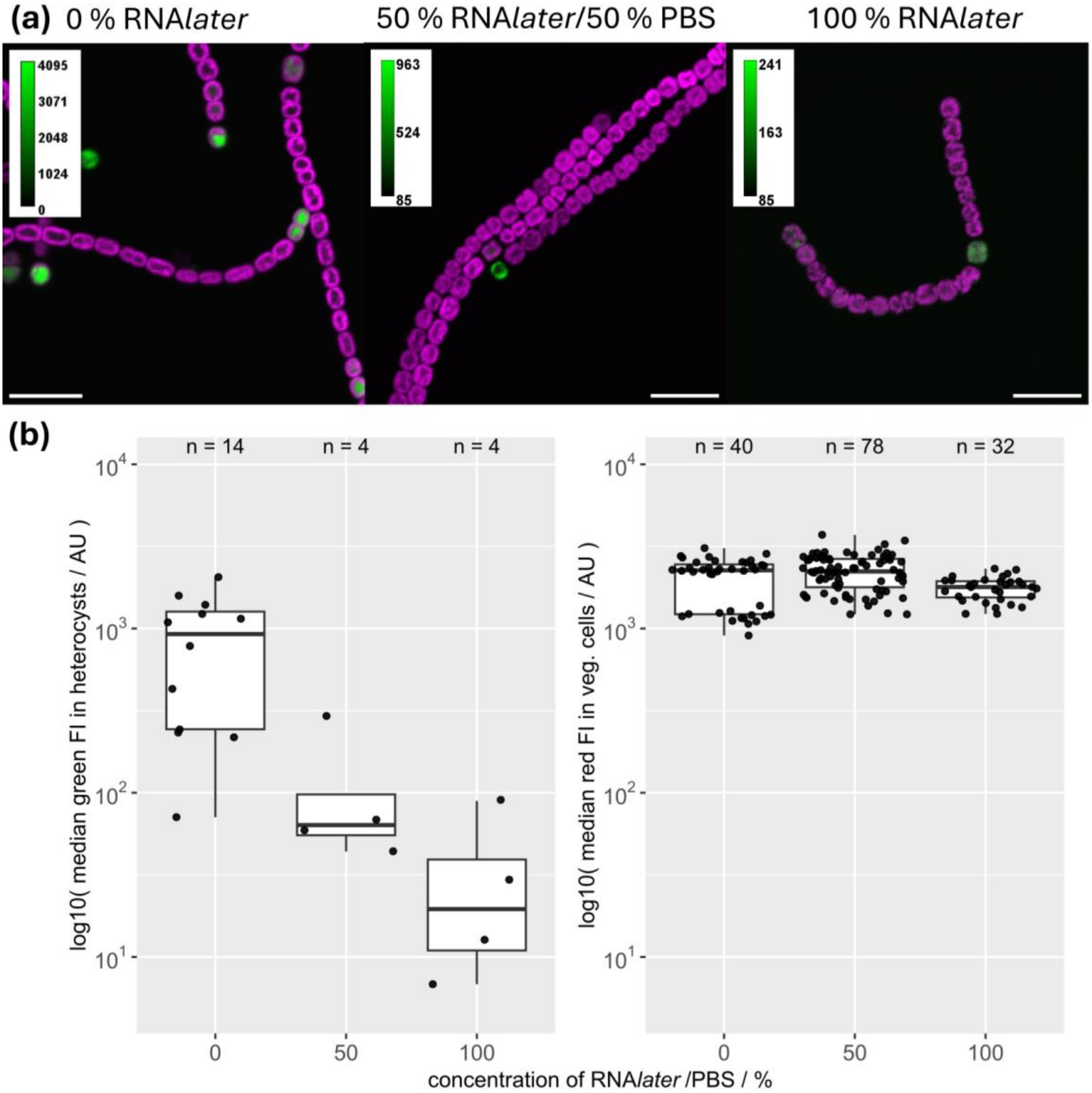
Stability of *Nostoc* 7120 filament properties in RNA*later* buffers. **(a)** Micrographs of *P_nsiR1.6_*-*gfpmut2* reporter strain after 96 h of nitrogen deprivation in dilutions of RNA*later*. Increasing RNA*later* percentages visibly reduced the green fluorescence from GFP reporter. Images scaled for visualization purposes. Scale bars: 10 µm. **(b)** Correlation of GFP fluorescence intensity and red autofluorescence with RNA*later* concentration. The median fluorescence intensities (FI) of heterocysts (left panel) or vegetative cells (right panel) are given on the ordinate axis in log scale (only the boxed values were considered). Sample sizes are indicated above their respective bar plots. Quantified with FIJI (Schindelin et al., 2012).

### An optimized RNA*later*/PBS formulation retains reporter fluorescence

We used a time course of nitrogen starvation in BG11_0_ medium to trigger the differentiation of heterocysts within filaments of a *Nostoc* 7120 reporter strain expressing the green fluorescence protein (GFP) under control of the P*_nsiR1.6_* promoter (Muro-Pastor, 2014). The stability of morphological markers, chlorophyll and GFP fluorescence was judged after 96 h of nitrogen starvation, after fixation in RNA*later*, an ammonium sulfate-containing storage solution (Malmstrom, 2015). Fluorescence microscopy showed that fixation in undiluted RNA*later* led to greatly reduced GFP fluorescence, while red autofluorescence remained mainly unaffected **(Figure 2)**. The mean green fluorescence intensity in heterocysts dropped from 1,275 ± 654 AU in 0 % RNAlater/100 % PBS buffer to 233 ± 75 AU in 50 % RNA*later*/50 % PBS, and to 138 ± 28 AU in 100 % RNA*later*, which corresponded to a six-fold and ten-fold reduction, respectively **(Figure 2b)**. We thus reasoned that carefully diluting RNA*later* with PBS would facilitate the identification of cells expressing the GFP marker, while maintaining a fixing effect on the cellular state.

### Flow cytometry reveals previously unresolved cell populations along a heterocyst-differentiation trajectory

To look at the possible detection of different cell types, an experiment was run where the *P_nsiR1.6_*-*gfpmut2* strain and wildtype (WT) were cultivated in BG11_0_ medium for 72 h. Samples were taken from separately cultivated triplicate cultures in standard BG11 medium, just before the removal of nitrogen (pre-culture, sample T0), then 10 h and every 24 h after nitrogen removal. The cell filaments were sonicated, stored in 100 % RNA*later*, sonicated after dilution with PBS to 50 % RNA*later/*50%PBS, filtered and subjected to flow cytometry according to forward scatter (FSC) indicating cell size, side scatter (SSC) as a proxy for cell density, green fluorescence intensity for GFP fluorescence, and red autofluorescence **(Figure 1)**. The data were visualized as 2D plots, as is shown exemplarily in **Figure 3a**, the triplicate data are shown in **Supplementary Figures S1 – S3**. The *P_nsiR1.6_*-*gfpmut2* strain synthesized GFP when heterocysts started to develop under nitrogen deprivation. To determine and quantify the different subsets of cells, gate templates were created (black ellipses, **Figure 3** and **Figures S1 – S3**). The comparability between the analyses was assured by the measurement of 0.5 µm yellow-green (YG) beads and 1 µm Crimson beads each day prior to the samples. The 2D plot of green fluorescence versus FSC showed a subpopulation of cells exhibiting strong green fluorescence. This subpopulation became prominent after 48 h of nitrogen starvation, and did not appear in the WT. Thus, this subpopulation highlighted the accumulation and relative numbers of heterocysts (**Figure 3**). Heterocysts displayed a lower red fluorescence compared to the vegetative cells, consistent with the lower amounts of photosynthetic pigments in these cells (Alberte et al., 1980; Fay, 1969; Thomas, 1970). Moreover, we noticed the existence of two heterocyst subpopulations according to distinct differences in the red fluorescence, called here heterocyst RA- (low red fluorescence) and RA-- (very low red fluorescence intensities). Their assignment as heterocysts was supported by plotting red against green fluorescence (**Figure 4**).

**Figure 3:**
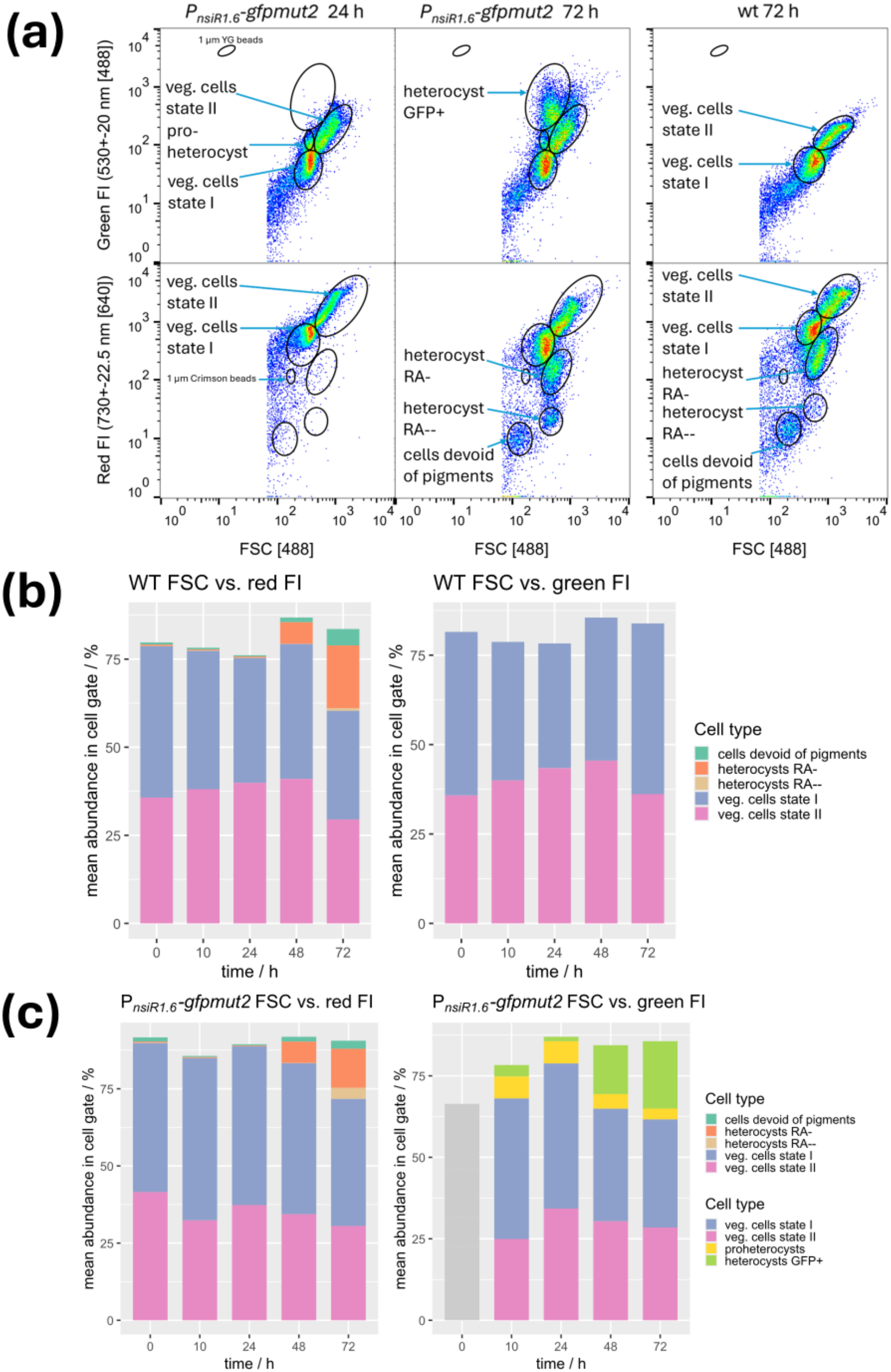
Flow cytometry plots and abundance analysis of cells from wildtype and *P_nsiR1.6_*-*gfpmut2* reporter strain grown under nitrogen limiting conditions. **(a)** Plots of events detected in the WT and P*_nsiR1_*-*gfpmut2* reporter strain cultivated under nitrogen-limiting conditions. Upper row: GFP (green FI) vs. FSC representation. Bottom row: Red autofluorescence (red FI) vs. FSC. Left column: P*_nsiR1_*-*gfpmut2* reporter strain after 24 h. Middle: P*_nsiR1.6_*-*gfpmut2* reporter strain after 72 h. The following cell types were identified in the P*_nsiR1.6_*-*gfpmut2* reporter strain: vegetative cells in states I and II, proheterocysts, and the heterocyst GFP+ cells. Right: WT after 72 h, no GFP+ cells. Bottom row: Discrimination by red autofluorescence vs. FSC. Left: P*_nsiR1.6_*-*gfpmut2* reporter strain after 24 h. Middle: P*_nsiR1.6_*-*gfpmut2* reporter strain after 72 h. The following cell types were identified for the P*_nsiR1.6_*-*gfpmut2* reporter strain: vegetative cells in states I and II, the heterocyst RA- and RA-- cell states, and cells devoid of pigments. Right: WT after 72 h with vegetative cell states I and II, heterocyst RA-, and cells devoid of pigments. 0.5 µm YG beads and 1 µm Crimson beads were used to calibrate samples for comparison. For the triplicate data, see **Figures S1 – S3**. **(b)** Abundancies of subpopulations of the WT. Subpopulations according to gate definitions in the red (left) and green (right) fluorescence channels. Abundancies are given as means of three replicates and in relation to the cell gate. **(c)** Abundancies of subpopulations of *P_nsiR1.6_*-*gfpmut2*. Subpopulations according to gate definitions in autofluorescence (red FI) (left) and GFP fluorescence (green FI; right). The FSC versus green fluorescence were not comparable for the preculture at T0 due to the heterogeneity of the cells under this condition (compare **Figure S1**). Abundancies are given as means of three replicates and in relation to the cell gate.

**Figure 4.**
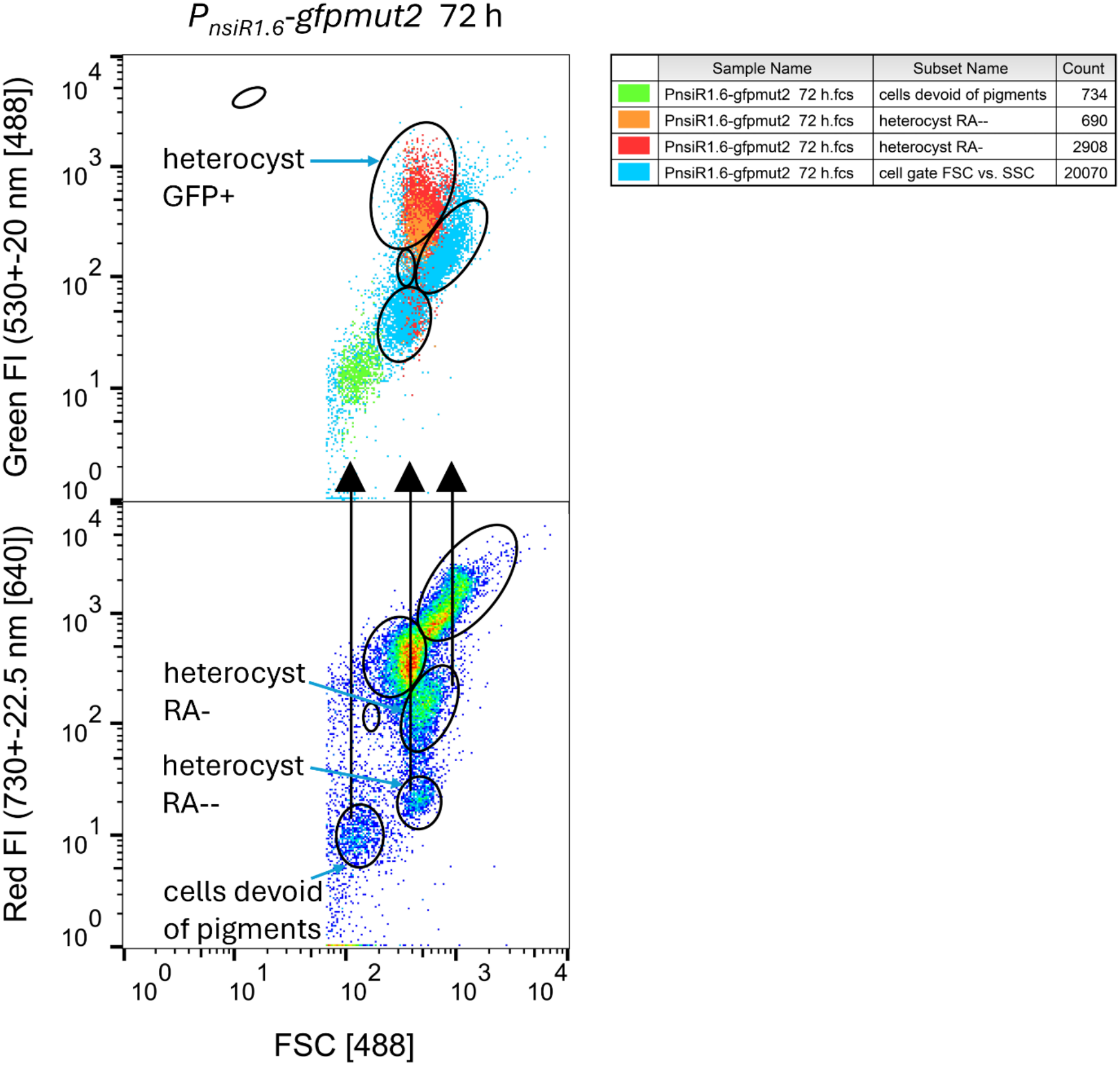
Flow cytometry overlay from the *P_nsiR1.6_*-*gfpmut2* strain after 72 h of nitrogen starvation. Plots of cells from the *P_nsiR1.6_*-*gfpmut2* reporter strain cultivated under nitrogen starvation for 72 h. Bottom panel: Discrimination by red autofluorescence (red FI) vs. FSC. Positions are indicated for three out of the five cell types identified for the *P_nsiR1.6_*-*gfpmut2* reporter strain: the heterocyst RA- cell state, the heterocyst RA-- cell state and cells devoid of pigments. In the upper panel, these were overlaid by GFP fluorescence (green FI) vs. FSC. The respective cell numbers are given to the right.

For the vegetative cells, we found two states in the green FI vs. FSC 2D plots, which appeared as single cells (state I) and short chains of cells (state II). Accordingly, state II cells had a higher FSC signal. Since the expression of the GFP reporter is heterocyst-specific, the vegetative cells exhibited none or very low green signals, but they kept the red fluorescence during the time course of nitrogen deprivation due to the continued presence of photosynthetic pigments. Another remarkable subpopulation emerged at the 10 h time point (**Figure 5**). These cells had a red autofluorescence similar to the vegetative cells, but also green fluorescence, although of lower intensity than the heterocysts. We thus interpreted these cells as an intermediate state between vegetative cells and heterocysts, previously termed as proheterocysts (Bradley & Carr, 1976; Fleming & Haselkorn, 1974; Talpasayi & Bahal, 1967). In the WT, a proheterocyst-associated cell population was not detected because of the lacking *gfp* reporter. In addition to the two heterocyst subpopulations RA- and RA-- described above, we found a third subpopulation with low red autofluorescence in the red FI vs. FSC 2D plots (**Figure 3**). These cells were devoid of any pigments and exhibited relatively small FSC signals. These populations thus appear as distinct developmental stages of heterocysts, transiting from proheterocysts to low (RA-), to very low (RA--), and finally no red fluorescent cells devoid of all pigments.

**Figure 5.**
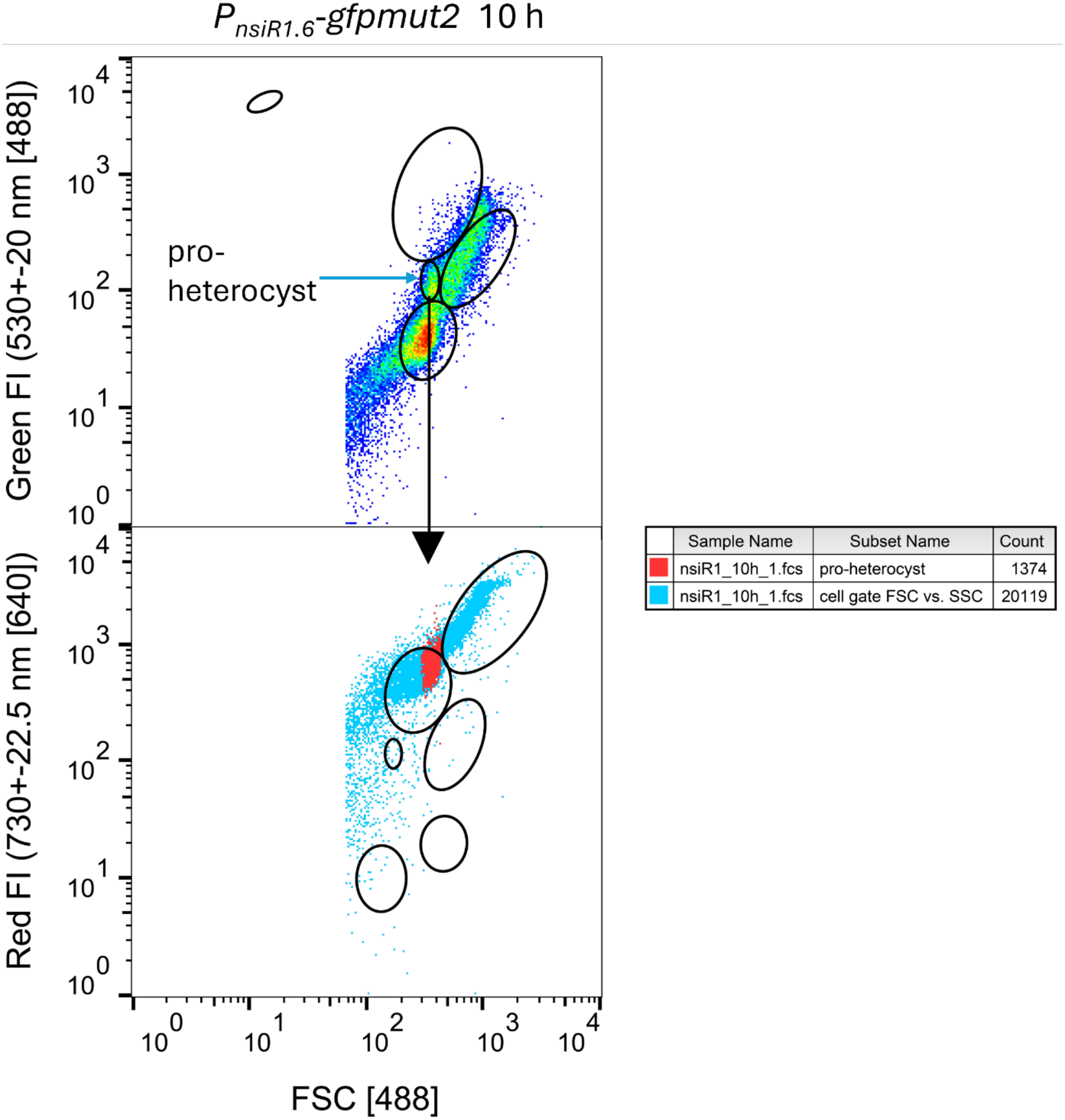
Flow cytometry overlay from the *P_nsiR1.6_*-*gfpmut2* strain at time point 10 h of nitrogen deprivation. Plots of cells from *P_nsiR1.6_*-*gfpmut2* reporter strain at 10 h of nitrogen starvation. The upper panel shows GFP vs. FSC. The proheterocyst population, one of the four cell types identified for the *P_nsiR1.6_*-*gfpmut2* reporter strain, is indicated. This was overlaid with the red autofluorescence vs. FSC in the bottom row. The respective cell numbers are given to the right.

We determined the abundancies of subpopulations during the nitrogen starvation time course for three separately cultivated replicates (**Figure 3** and **Figure S4**). For the WT, vegetative cells in state I made up between 30 and 50 % in relation to all cells in the cell gate, while the abundance of vegetative cells in state II was slightly lower, with 25 – 45 % in the red FI vs. FSC 2D plots. Similar distributions were obtained for vegetative cell states I and II in the green FI vs. FSC 2D plots (**Figure S4**). The abundance of heterocyst RA- cells and heterocysts RA-- was low before 48 h, then increased to ∼ 5 % and ∼ 0.1 % and peaked at 72 h with 15 % and 1 %, respectively. Cells devoid of pigments amounted in most samples to < 1 % of the total, except at 72 h when their abundance reached about 5 %.

In the *P_nsiR1.6_*-*gfpmut2* reporter strain, we determined 35 – 55 % abundances for cells of the vegetative state I subpopulation and 30 – 45 % for the vegetative state II subpopulation based on red autofluorescence. Heterocysts RA- and RA-- reached ∼15 % and 3 – 4 %, respectively, at the 72 h time point (**Figure S4**). The abundance of cells devoid of pigments was < 1 % before 48 h and increased to 3 % at 72 h. The analysis of subpopulations discriminated by green fluorescence (heterocysts GFP+, proheterocysts; see **Figure 3c**, right) revealed 1 – 2 % abundance for heterocysts GFP+ at 24 h, 15 % at 48 h and 20 % at 72 h. Cells of the proheterocyst subpopulation appeared with ∼ 7 % at 10 h, and then remained at 3 – 6 % at the 48 h and 72 h time points (**Figure 3c**), likely indicating that a steady-state was reached.

### Validation of cytometric gating with fluorescence microscopy

To validate the affiliation to the various physiological states determined in the flow cytometry plots, we sorted the respective cell subsets of the WT and *P_nsiR1.6_*-*gfpmut2* strains for microscopy **(Figures 6 and 7)**, determined the number of cells in the remaining filaments, as well as the length and width of the individual cells **(Figure 8a)**. The vegetative subpopulations state I appeared as mostly single cells, while state II cells were short cell chains, which were not completely separated into single cells. These trichomes contained 3.18 ± 1.17 cells for the WT and 2.76 ± 1.12 cells for the *P_nsiR1.6_*-*gfpmut2* strain, respectively **(Figure 8b)**.

**Figure 6.**
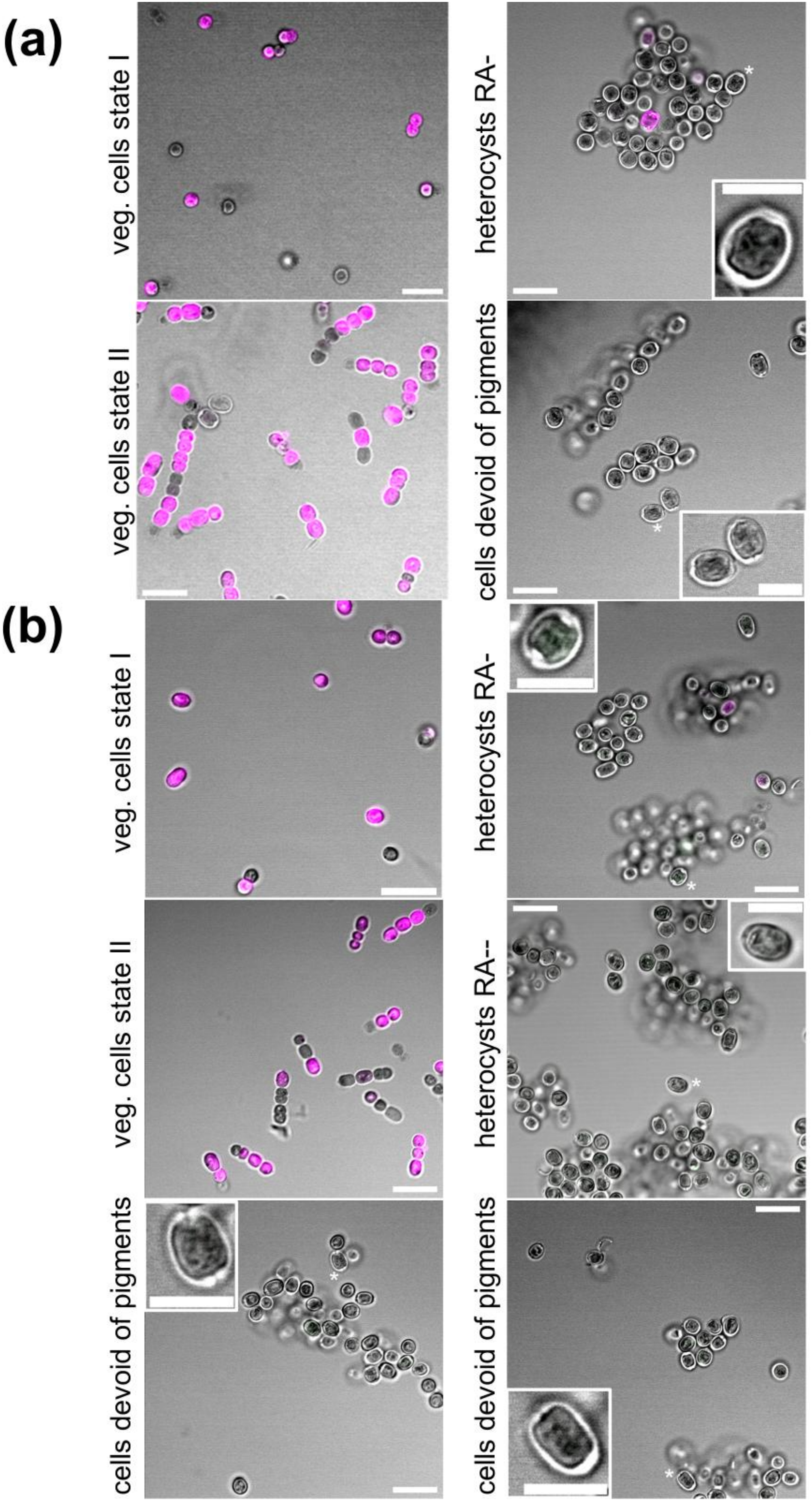
Fluorescence microscopic characterization of sorted subpopulations from *Nostoc* 7120 WT and *P_nsiR1.6_*-*gfpmut2* at 72 h of nitrogen deprivation. **(a)** Micrographs of sorted WT cell subpopulations. Vegetative cells state I and II (left panel), and heterocysts RA- and cells devoid of pigments (right panel). The vegetative cells showed intense red autofluorescence, while only reduced fluorescence was observed for the RA- heterocysts, and none for the cells devoid of pigments. **(b)** Micrographs of sorted subpopulations of vegetative cells state I and II, heterocysts RA- and RA--, and cells devoid of pigments of the *P_nsiR1.6_*-*gfpmut2* reporter strain. Vegetative cells in states I & II exhibited intense red autofluorescence, while subpopulations heterocysts RA-, RA--, and cells devoid of pigments exhibited strongly reduced or no red autofluorescence. The subpopulation of RA- heterocysts (upper right) exhibited residual red autofluorescence and GFP fluorescence as highlighted in the heterocyst example marked with an asterisk and enlarged in the inset. Such residual fluorescence was not observed for the RA-- heterocysts and the cells devoid of any pigments. Scale bars: 10 µm. Zoom-in: magnification of heterocysts indicated by asterisks to exemplify morphology. Scale bar: 5 µm. Transmission channels scaled for visualization purposes.

**Figure 7.**
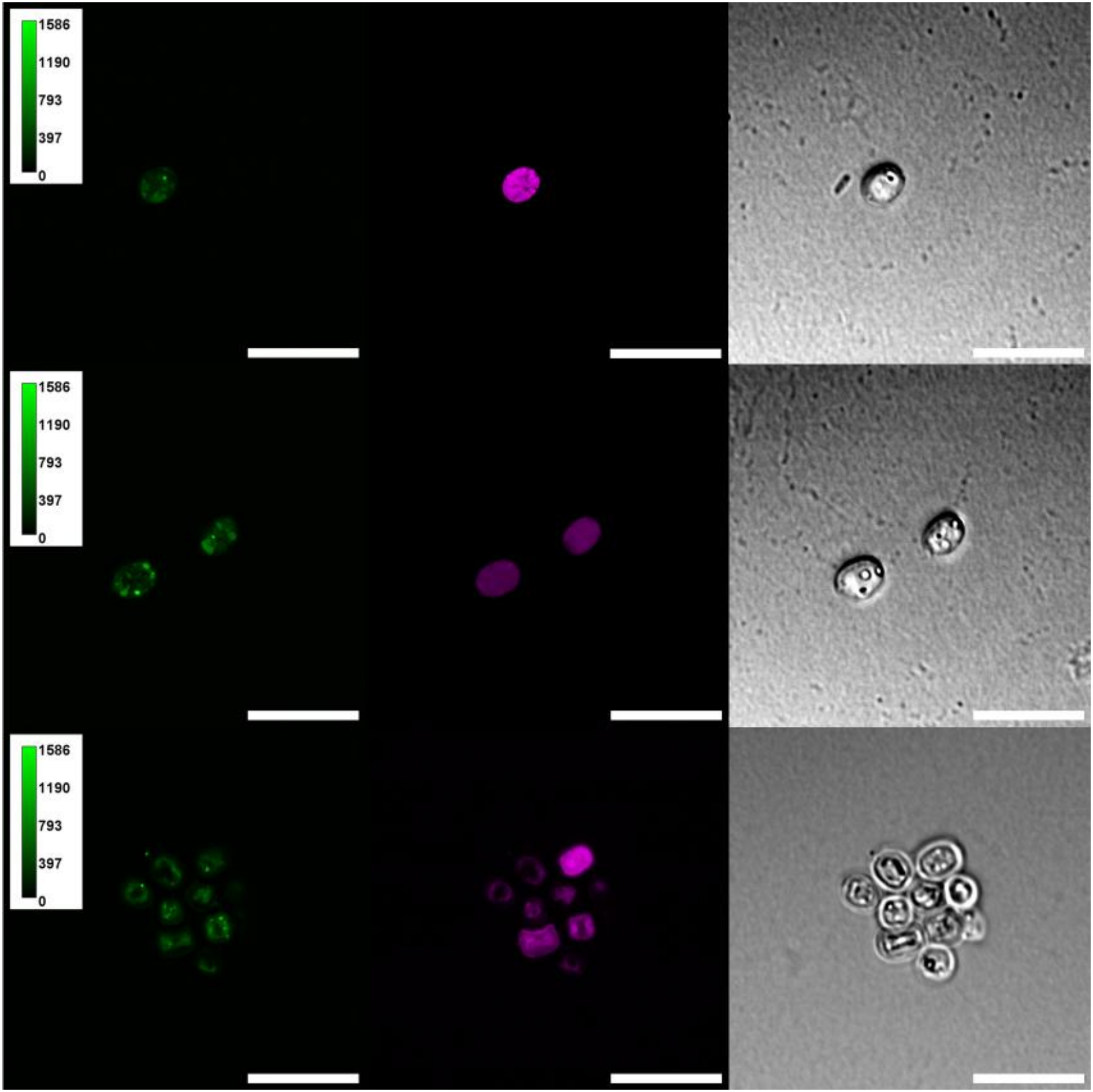
Fluorescence microscopic characterization of sorted cells of the proheterocysts subpopulation from *P_nsiR1.6_*-*gfpmut2* at 24 h of nitrogen deprivation. Left: GFP fluorescence, middle: red autofluorescence, right: transmission channels. Scale bars: 10 µm. Green channels were scaled proportionally for visualization purposes. Transmission channels were scaled for visualization purposes. Several representative examples are shown.

**Figure 8.**
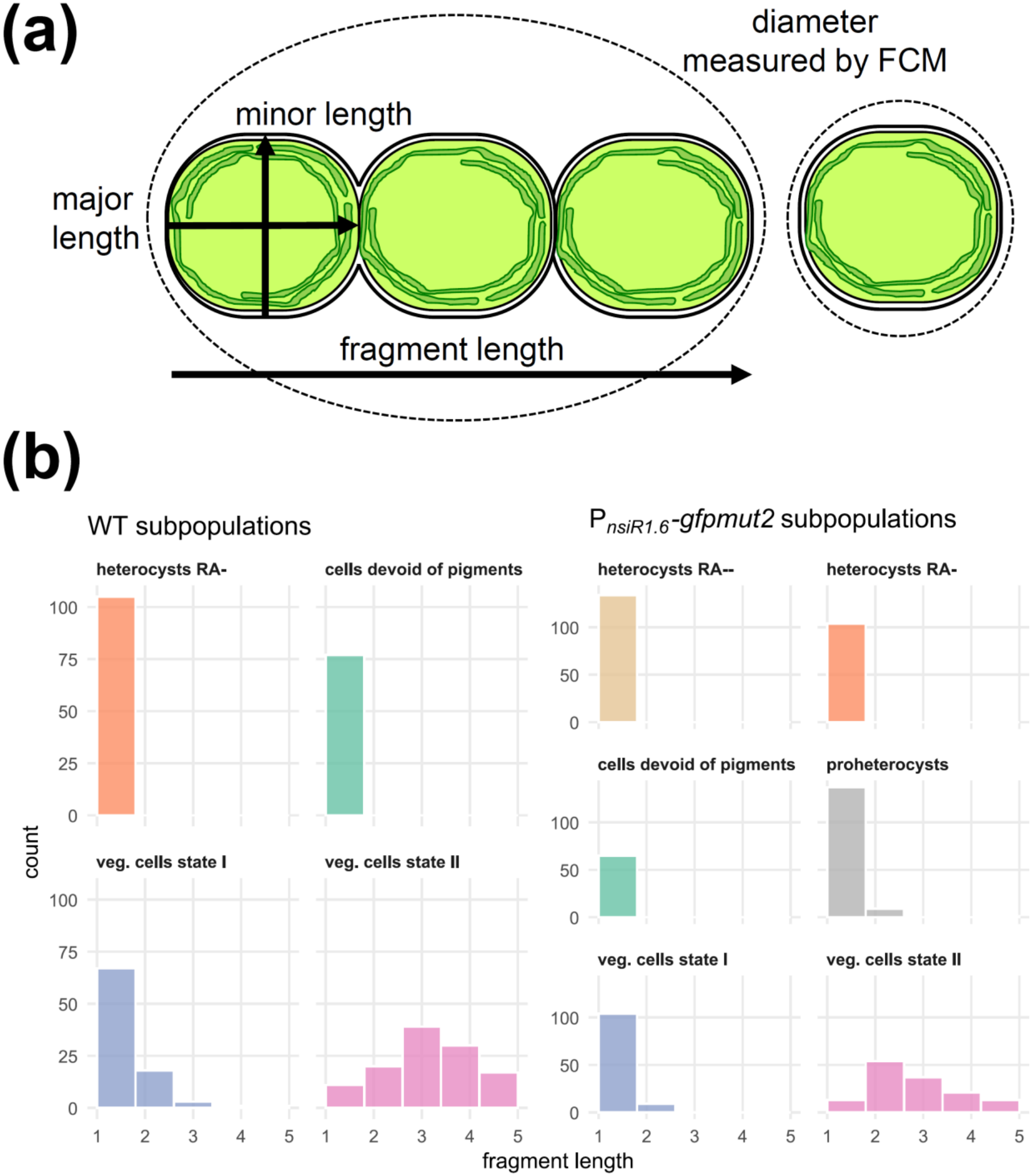
Cell and filament fragment parameters for sorted subpopulations as validated by microscopy. **(a)** The cell numbers per filament fragment after ultrasonic breaking of filaments and sorting by flow cytometry was counted manually in the microscope (fragment length). The fragment chosen here for illustration consists of three cells. In parallel, cell sizes were determined by measuring the major and minor cell lengths in the microscope (**Table 1, Figure S5**). In flow cytometry, FSC was used to measure the diameters of fragments (left) or cells (right) as a proxy for their sizes. **(b)** Filament fragment lengths (cell numbers) evaluated by microscopy. The subpopulations were sorted by flow cytometry. Left: subpopulations of the WT, right: subpopulations of the *P_nsiR1.6_*-*gfpmut2* reporter strain. In total, 389 WT cells and 697 *P_nsiR1.6_*-*gfpmut2* cells on micrographs were assessed manually using FIJI (Schindelin et al., 2012).

**Table 1.** Sizes of individual cells from distinct WT and *P_nsiR1.6_*-*gfpmut2* subpopulations according to microscopic analysis (**Figure 8a**). The cultures were sampled after 72 h of nitrogen starvation. The cell size distributions are visualized in **Figure S5.**

| **Strain** | **Subpopulation** | **n** | **Mean length major axis / µm** | **Mean length minor axis / µm** | **Area / µm<sup>2</sup>** |
|---|---|---|---|---|---|
| WT | veg. cells state I | 115 | 3.27 ± 0.52 | 2.93 ± 0.47 | 7.67 ± 2.29 |
|  | veg. cells state II | 501 | 3.65 ± 0.54 | 3.10 ± 0.48 | 9.04 ± 2.58 |
|  | heterocysts RA- | 105 | 4.05 ± 0.47 | 3.55 ± 0.38 | 11.4 ± 2.37 |
|  | devoid of pigments | 77 | 4.25 ± 0.46 | 3.55 ± 0.38 | 12.1 ± 2.29 |
| *P<sub>nsiR1.6</sub>-gfpmut2* | veg. cells state I | 108 | 3.76 ± 0.61 | 3.01 ± 0.49 | 9.06 ± 2.76 |
|  | veg. cells state II | 391 | 3.43 ± 0.60 | 2.86 ± 0.40 | 7.85 ± 2.31 |
|  | proheterocysts | 155 | 3.42 ± 0.50 | 2.90 ± 0.33 | 7.88 ± 2.00 |
|  | heterocysts RA- | 104 | 3.84 ± 0.41 | 3.18 ± 0.31 | 9.63 ± 1.71 |
|  | heterocysts RA-- | 64 | 3.86 ± 0.45 | 3.18 ± 0.27 | 9.69 ± 1.65 |
|  | devoid of pigments | 65 | 3.80 ± 0.51 | 3.15 ± 0.31 | 9.46 ± 2.04 |

The RA- and RA-- heterocyst subpopulations exhibited slightly to more reduced autofluorescence levels and larger FSC signals compared to the vegetative cells from state I, which was mirrored in the microscopic analysis. The sorted heterocyst subset represented cells of a distinct oval morphology, as well as thicker cell wall envelopes and greater cell sizes. The microscopic evaluation confirmed that the heterocyst subpopulations consisted of single cells, both in the WT and in the *P_nsiR1.6_*-*gfpmut2* reporter strain **(Figure 8b)**.

The proheterocyst subpopulation of the *P_nsiR1.6_*-*gfpmut2* strain consisted of single cells (∼ 1.08 ± 0.4 cells), similar to the corresponding vegetative cells state I subpopulation. The sorted cells showed red as well as green fluorescence comparable to vegetative cells state I, and heterocysts RA-/GFP+, respectively **(Figure 5)**.

The size of individual cells in the sorted cell populations were derived from the microscopic cell images and are given in **Table 1**. Heterocysts were significantly larger than cells from the vegetative cells state I subpopulation (significant for the WT in major and minor axis length (p-value < 0.001), and in minor axis length for the *P_nsiR1.6_*-*gfpmut2* strain (p-value < 0.003, two-sided Welch’s test)). Cells of vegetative cells state II chains matched their single-celled counterparts of state I in size and cells from the proheterocyst subpopulation of *P_nsiR1.6_*-*gfpmut2* on average matched in size the cells in vegetative state I (**Table 1**).

## DISCUSSION

The differentiation of heterocysts and their cooperation with vegetative cells is controlled by an extensive network of regulators. While the transcription factors NtcA and HetR are well-known as key regulators of heterocyst differentiation (Buikema & Haselkorn, 1991; Frías et al., 1994; Wei et al., 1994), more recent genome-wide analyses have suggested the involvement of hundreds of non-coding RNAs (antisense RNAs, asRNAs; small RNAs, sRNAs) in this process (Brenes-Álvarez et al., 2016, 2019; Ionescu et al., 2010). Several sRNAs in *Nostoc* 7120 are regulated by the availability of nitrogen and were defined as <u>N</u>itrogen <u>s</u>tarvation induced <u>R</u>NAs (NsiR) (Mitschke et al., 2011). Some of these sRNAs, such as NsiR3, are involved in the remodeling of heterocyst metabolism (Álvarez-Escribano et al., 2021), while others, such as NsiR1, regulate core aspects of the developmental process (Brenes-Álvarez et al., 2022).

Here, we used a high-sensitive indicator line of *Nostoc* 7120 carrying the GFP reporter under control of the promoter driving transcription of the sixth NsiR1 repeat, P*_nsiR1.6_*-*gfpmut2* (Muro-Pastor, 2014, p.). Using the P*_nsiR1.6_*-*gfpmut2* reporter strain, we were able to flow cytometrically define the cell subpopulations for mature heterocysts (RA-/GFP+, RA--/GFP+, and cells devoid of all pigments (**Figure 4**) and vegetative cell states I and II (GFP-) for cell sorting. Owing to the early and strong expression of GFP, a subpopulation of proheterocysts was clearly detected by flow cytometry appearing first at 10 h in our nitrogen starvation time course (**Figure 5**). The appearance of larger, mature heterocysts (RA-/GFP+) was observed starting from the 48 h time point, followed by the appearance of further matured heterocysts with even more strongly reduced red autofluorescence (RA--/GFP+) at 72 h. Our cultures were grown without additional CO_2_ supplementation, which explains why mature heterocysts became prominent only at 48 h of cultivation although proheterocysts were first observed at 10 h.

Furthermore, another subpopulation of cells devoid of pigments, but morphologically smaller compared to mature heterocysts appeared at 48 h at a frequency of ∼ 1 %, and reached a frequency of ∼ 3 – 4 % at 72 h, leading us to speculate that these might be inactivated heterocysts shed by trichomes already before homogenization. In future studies, it could be worthwhile to explore the fate of heterocysts upon ageing in more detail, which is essentially unexplored compared to the plethora of studies concerned with their initiation and differentiation.

From the microscopic evaluation we could derive cell size parameters for all subpopulations of cells as well as fragment lengths after homogenization **(Table 1**, **Figures 8 and S5)**. Vegetative cells of subpopulations of state I and II were generally of comparable sizes and smaller than RA- and RA-- heterocysts, and cells devoid of pigments. These findings are consistent with previous reports on heterocysts (major axis ∼ 4.25 µm x ∼ 3.75 µm (Li et al., 2021)), as well as vegetative cells (3.95 ± 0.6 µm x 3.65 ± 0.9 µm for BG11 and 24 h nitrogen starvation, as well as 3.75 ± 1.0 µm x 3.75 ± 0.5 µm (Li et al., 2021), depending on conditions. Thus, the values determined here for WT RA- and RA-- heterocysts (**Table 1**), match the previous reports. In contrast, *P_nsiR1.6_*-*gfpmut2* heterocysts were somewhat smaller, which, however, did not compromise the efficacy of cell sorting.

The use of the reporter line *P_nsiR1.6_*-*gfpmut2* enables sorting of a subpopulation enriched in proheterocysts at a critical point of development, and could be extended to other time points of the developmental time course. Additionally, it holds potential for a more thorough characterization of cell type dynamics during nitrogen deprivation and the isolation of vegetative as well as heterocyst subpopulations with a non-destructive homogenization treatment, thereby enabling downstream analyses of subpopulations.

## MATERIALS AND METHODS

### Cultivation & strains

Cultures of wild-type *Nostoc* 7120 and *P_nsiR1.6_*-*gfpmut2* (Muro-Pastor, 2014) were grown photoautotrophically at 30 °C and 50 µE in BG11 medium (Rippka et al., 1979) with constant shaking. *P_nsiR1.6_*-*gfpmut2* cultures were supplemented with 1.5 µg/ml streptomycin (Sm) and spectinomycin (Sp) each. To induce heterocyst differentiation, cultures were centrifuged for 1 min at 3,270 x *g* at room temperature (RT) and resuspended in BG11 medium without supplementation of nitrate (BG11_0_) after washing with BG11_0_.

### Time course of heterocyst differentiation

WT and *P_nsiR1.6_*-*gfpmut2* strains were grown photoautotrophically in BG11 or BG11 SmSp to an OD_750_ of ∼ 1.0 and heterocyst differentiation induced as described above with BG11_0_ after sampling the 0 h time point. Filaments were collected 10, 24, 48 and 72 h into the heterocyst differentiation by centrifugation at 3,270 x *g* for 1 min and submersion of the pellet in 100 % RNA*later*™ (Invitrogen™, Waltham, MA, USA, AM7020) followed by storage at 4 °C.

For the RNA*later* dilution experiment, *P_nsiR1.6_*-*gfpmut2* was cultivated as described above and heterocyst differentiation induced by resuspending in BG11_0_ medium. Filaments were centrifuged at the 96 h time point and spotted on BG11_0_ agar after resuspending in appropriate RNA*later*/PBS (140 mM NaCl, 2.7 mM KCl, 10 mM Na_2_HPO_4_ · 2 H_2_O, 1.8 mM KH_2_PO_4_, pH 7.3) medium and subsequently imaged as described below. Images were analyzed with Fiji (ImageJ 1.45s (Schindelin et al., 2012)).

### Homogenization protocol details

Homogenization was adapted from Abbaszade et al. (2025). In short, the cell filaments stored in 100 % RNA*later* were diluted either with PBS to 50 % RNA*later*/50 % PBS solution for the time-course experiment, alternatively with MilliQ water to a 50 % RNA*later*/50 % MilliQ water solution. In both cases, the cell filaments were separated by swirling the solution ten times using a 2 mL syringe with a 23G needle. Afterwards, the cell filament suspension was sonicated (20 % duty cycle, 200 W) for 2 × 12 s with Branson Ultrasonics™ Microtips and a Branson Sonifier 250 (Branson Ultrasonics™, Brookfield, CO, USA). The solution was filtered through a 50 µm CellTrics mesh (Sysmex) and stored at 4 °C until measurement or sorting, which was done on the same day.

### Flow cytometry details

The cells were measured using a BD Influx v7 Sorter with the BD FACS Sortware 1.2.0.142 (Becton, Dickinson and Company, Franklin Lakes, NJ, USA). The instrument was equipped with a 488 nm Sapphire OPS laser (400 mW, Coherent, Santa Clara, CA, USA) and a 640 nm 56CLC100 laser (120 mW, Melles Griot, Carlsbad, CA, USA). The 488 nm laser light was used to detect the forward scatter (FSC, 488 ± 10 nm band pass filter, PMT 1) related to cell size, the side scatter (SSC, 488 ± 10 nm band pass filter, PMT 2, trigger signal) related to cell density, and the green fluorescence of GFP (530 ± 20 nm band pass filter, PMT 3). The red fluorescence of pigments (730 ± 22.5 nm band pass filter, PMT 8) was measured using the 640 nm laser. Light was detected by Hamamatsu R3896 PMTs in C6270 sockets (Hamamatsu, 211 Hamamatsu City, Japan).

The fluidic system was run at 33 psi sheath pressure using a 70 μm nozzle. As sheath fluid, FACSFlow buffer (BD) was used. Samples were measured and sorted at a speed of around 10,000 events s^−1^. For the daily optical calibration of the cytometer in the linear range, 1 μm blue fluorescent FluoSpheres and 2 μm yellow-green fluorescent FluoSpheres (both Thermo Fisher Scientific, F-8815 and F8827, Waltham, MA, USA) were used. For calibration in the logarithmic range, 0.5 μm yellow-green FluoSpheres (YG beads) were applied for the green fluorescence and 1 µm crimson FluoSpheres (Crimson beads; both from Thermo Fisher Scientific, F-8813 and F-8816) for the red fluorescence. Before measurement, the homogenized samples were filtered with a 50 μm CellTrics mesh filter (Sysmex Partec, Görlitz, Germany) to prevent clogging of the nozzle. 20,000 events per sample were measured in a cell gate (SSC versus FSC) in the 2D-plot defined as cells excluding particles and background of the device. All cytometric data are available in the open repository http://zenodo.org (Müller et al., 2026) under the accession number 24712411.

Cell sorting was done using the most accurate sort mode “1.0 drop Pure” and 4-way sorting of the gated clusters of FSC vs. red fluorescence. The respective cell event number was sorted directly into 1.7 mL sterile and RNase-free tubes (SafeSeal Microcentrifuge tubes, Sorenson, BioScience, West Salt Lake City, Utah, USA). Tubes were preloaded with the respective volume of 100 % RNA*later* corresponding to the sorted drop volume (for 1*10^6^ cells 800 µL, for 1*10^5^ cells 80 µL) to finish at 50 % RNA*later*/50 % sorting buffer (FACSFlow). Directly after sorting tubes were stored at 4 °C for potential further usage.

### Fluorescence microscopy and image analysis

Sorted cell populations were centrifuged for 5 min at 9,000 x *g* and 5 µl of the bottom fraction spotted on BG11 agar. Images were collected using a Nikon Eclipse T1 confocal microscope system with a Nikon CFI Plan apochromat VC 60 × 1.4 oil immersion objective as described previously (Brenes-Álvarez et al., 2025) and analyzed with Fiji (ImageJ 1.45s (Schindelin et al., 2012)). In short, individual cells were fit with the Ellipsis Tool in the transmission channel and analyzed with the Measure Tool.

Images of sorted proheterocysts in **Figure 7** were collected with a Plan-Apochromat 63x/1.40 oil immersion objective and DIC M27 condensor mounted on an inverted confocal laser scanning microscope Zeiss LSM880 Observer with an airyscan detector attached. Samples were excited using 488 nm (GFP) and 633 nm (photosynthetic pigments) lasers (Zeiss) and fluorescent emission recorded using the airyscan detector (band pass filter 420 - 480 nm/495 - 550 nm for GFP, none for 633 nm excitation).

## Supporting information

Supplementary Material with Figures S1 to S5.

## Abbreviations

GFP: green fluorescent protein;
NsiR: Nitrogen starvation induced sRNA;
PCC: Pasteur Culture Collection

## FUNDING

This work was supported by the Deutsche Forschungsgemeinschaft (DFG) within the SPP 2389 priority program “Emergent Functions of Bacterial Multicellularity” (Grants 503905203 to GA and SM, and 503940974 to WRH, as well as by grant BR 7198/2-1 to MBA. The ZEISS LSM 880 Observer / Fast Airyscan was funded by a DFG 91b grant no. 317784314.

## CONFLICT OF INTEREST

The authors declare that they have no conflicts of interest.

## ACKNOWLEDGEMENTS

We appreciate the gift of strain *P_nsiR1.6_*-*gfpmut2* by Alicia Muro-Pastor (Sevilla, Spain). We thank the staff of the Life Imaging Center (LIC) of the University of Freiburg for help with their microscopy resources and the excellent support in image recording and analysis. We are especially thankful for the assistance of Dr. Angela Naumann (LIC) concerning airyscan detection.

## AUTHOR CONTRIBUTIONS

The project was initiated by S.M., M.B.A and W.R.H. M.B. and F.S. performed the experiments. Flow cytometry protocols were developed by M.B., F.S., and G.A. Microscopic analyses were done by M.B; M.B., S.M., and W.R.H. wrote the manuscript with input from all authors.

## Notes

### Competing Interest Statement

The authors have declared no competing interest.

## REFERENCES

Abbaszade, G., Stückrath, K., & Müller, S. (2025). Bacterial colony biopsies: Spatial discrimination of heterogeneous cell types by cytometric fingerprinting. Methods in Ecology and Evolution, 16(5), 972–987. 10.1111/2041-210X.70022

Alberte, R. S., Tel-Or, E., Packer, L., & Thornber, J. P. (1980). Functional organisation of the photo-synthetic apparatus in heterocysts of nitrogen-fixing cyanobacteria. Nature, 284(5755), 481–483.

Álvarez-Escribano, I., Brenes-Álvarez, M., Olmedo-Verd, E., Georg, J., Hess, W. R., Vioque, A., & Muro-Pastor, A. M. (2021). NsiR3, a nitrogen stress-inducible small RNA, regulates proline oxidase expression in the cyanobacterium *Nostoc* sp. PCC 7120. The FEBS Journal, 288(5), 1614–1629. 10.1111/febs.15516

Azevedo, R., Rodriguez, E., Figueiredo, D., Peixoto, F., & Santos, C. (2012). Methodologies for the study of filamentous cyanobacteria by flow cytometry. Fresenius Environmental Bulletin, 21(3), 679–684.

Bradley, S., & Carr, N. G. (1976). Heterocyst and nitrogenase development in *Anabaena cylindrica*. Microbiology, 96(1), 175–184. 10.1099/00221287-96-1-175

Brenes-Álvarez, M., Mitschke, J., Olmedo-Verd, E., Georg, J., Hess, W. R., Vioque, A., & Muro-Pastor, A. M. (2019). Elements of the heterocyst-specific transcriptome unravelled by co-expression analysis in *Nostoc* sp. PCC 7120. Environmental Microbiology, 21(7), 2544–2558. 10.1111/1462-2920.14647

Brenes-Álvarez, M., Olmedo-Verd, E., Vioque, A., & Muro-Pastor, A. M. (2016). Identification of conserved and potentially regulatory small RNAs in heterocystous cyanobacteria. Frontiers in Microbiology, 7, 48. 10.3389/fmicb.2016.00048

Brenes-Álvarez, M., Ropp, H. R., Papagiannidis, D., Potel, C. M., Stein, F., Scholz, I., Steglich, C., Savitski, M. M., Vioque, A., Muro-Pastor, A. M., & Hess, W. R. (2025). R-DeeP/TripepSVM identifies the RNA-binding OB-fold-like protein PatR as regulator of heterocyst patterning. Nucleic Acids Research, 53(3), gkae1247. 10.1093/nar/gkae1247

Brenes-Álvarez, M., Vioque, A., & Muro-Pastor, A. M. (2022). The heterocyst-specific small RNA NsiR1 regulates the commitment to differentiation in *Nostoc*. Microbiology Spectrum, 10(2), e02274–21. 10.1128/spectrum.02274-21

Buikema, W. J., & Haselkorn, R. (1991). Characterization of a gene controlling heterocyst differentiation in the cyanobacterium *Anabaena* 7120. Genes & Development, 5(2), 321–330. 10.1101/gad.5.2.321

Ermakova, M., & Allahverdiyeva, Y. (2015). Isolation of heterocysts from *Anabaena* sp. PCC 7120. Bio-Protocol, 5(8), e1456–e1456.

Fay, P. (1969). Cell differentiation and pigment composition in *Anabaena cylindrica*. Archiv für Mikrobiologie, 67(1), 62–70.

Fleming, H., & Haselkorn, R. (1974). The program of protein synthesis during heterocyst differentiation in nitrogen-fixing blue-green algae. Cell, 3(2), 159–170. 10.1016/0092-8674(74)90121-4

Flores, E., & Herrero, A. (2010). Compartmentalized function through cell differentiation in filamentous cyanobacteria. Nature Reviews Microbiology, 8(1), 39–50. 10.1038/nrmicro2242

Flores, E., Picossi, S., Valladares, A., & Herrero, A. (2019). Transcriptional regulation of development in heterocyst-forming cyanobacteria. Biochimica et Biophysica Acta. Gene Regulatory Mechanisms, 1862(7), 673–684. 10.1016/j.bbagrm.2018.04.006

Fowler, D., Coyle, M., Skiba, U., Sutton, M. A., Cape, J. N., Reis, S., Sheppard, L. J., Jenkins, A., Grizzetti, B., Galloway, J. N., Vitousek, P., Leach, A., Bouwman, A. F., Butterbach-Bahl, K., Dentener, F., Stevenson, D., Amann, M., & Voss, M. (2013). The global nitrogen cycle in the twenty-first century. Philosophical Transactions of the Royal Society B: Biological Sciences, 368(1621), 20130164. 10.1098/rstb.2013.0164

Frías, J. E., Flores, E., & Herrero, A. (1994). Requirement of the regulatory protein NtcA for the expression of nitrogen assimilation and heterocyst development genes in the cyanobacterium *Anabaena* sp. PCC7120. Molecular Microbiology, 14(4), 823–832. 10.1111/j.1365-2958.1994.tb01318.x

Haselkorn, R. (1978). Heterocysts. Annual Review of Plant Physiology, 29(1), 319–344. 10.1146/annurev.pp.29.060178.001535

Ionescu, D., Voss, B., Oren, A., Hess, W. R., & Muro-Pastor, A. M. (2010). Heterocyst-specific transcription of NsiR1, a non-coding RNA encoded in a tandem array of direct repeats in cyanobacteria. Journal of Molecular Biology, 398(2), 177–188. 10.1016/j.jmb.2010.03.010

Kaneko, T., Nakamura, Y., Wolk, C. P., Kuritz, T., Sasamoto, S., Watanabe, A., Iriguchi, M., Ishikawa, A., Kawashima, K., & Kimura, T. (2001). Complete genomic sequence of the filamentous nitrogen-fixing cyanobacterium *Anabaena* sp. Strain PCC 7120. DNA Research, 8(5), 205–213.

Li, C., Zhang, H., Du, Y., Zhang, W., & Xu, X. (2021). Effects of PatU3 peptides on cell size and heterocyst frequency of *Anabaena* sp. strain PCC 7120. Journal of Bacteriology, 203(13), e0010821. 10.1128/jb.00108-21

Malmstrom, R. (2015, October 12). RNAlater Recipe. https://www.protocols.io/view/RNAlater-Recipe-rm7vzn22vx1w/v1

Mitschke, J., Vioque, A., Haas, F., Hess, W. R., & Muro-Pastor, A. M. (2011). Dynamics of transcriptional start site selection during nitrogen stress-induced cell differentiation in *Anabaena* sp. PCC 7120. Proceedings of the National Academy of Sciences USA, 108, 20130–20135. 10.1073/pnas.1112724108

Müller, S., Abbaszade, G., & Schattenberg, F. (2026). *Fractionation of heterocysts and vegetative cells of multicellular cyanobacteria by flow cytometry* [Data set]. Zenodo. 10.5281/zenodo.24712411

Muro-Pastor, A. M. (2014). The heterocyst-specific NsiR1 small RNA is an early marker of cell differentiation in cyanobacterial filaments. mBio, 5(3), e01079–01014. 10.1128/mBio.01079-14

Muro-Pastor, A. M., & Hess, W. R. (2012). Heterocyst differentiation: From single mutants to global approaches. Trends in Microbiology, 20(11), 548–557.

Park, J.-J., Lechno-Yossef, S., Wolk, C. P., & Vieille, C. (2013). Cell-specific gene expression in *Anabaena variabilis* grown phototrophically, mixotrophically, and heterotrophically. BMC Genomics, 14(1), 759. 10.1186/1471-2164-14-759

Peterson, R. B., & Wolk, C. P. (1978). High recovery of nitrogenase activity and of^55^ Fe-labeled nitrogenase in heterocysts isolated from *Anabaena variabilis*. Proceedings of the National Academy of Sciences, 75(12), 6271–6275. 10.1073/pnas.75.12.6271

Rippka, R., Deruelles, J., Waterbury, J. B., Herdman, M., & Stanier, R. Y. (1979). Generic assignments, strain histories and properties of pure cultures of cyanobacteria. Microbiology, 111(1), 1–61. 10.1099/00221287-111-1-1

Sakr, S., Thyssen, M., Denis, M., & Zhang, C.-C. (2006). Relationship among several key cell cycle events in the developmental cyanobacterium *Anabaena* sp. Strain PCC 7120. Journal of Bacteriology, 188(16), 5958–5965. 10.1128/jb.00524-06

Schindelin, J., Arganda-Carreras, I., Frise, E., Kaynig, V., Longair, M., Pietzsch, T., Preibisch, S., Rueden, C., Saalfeld, S., & Schmid, B. (2012). Fiji: An open-source platform for biological-image analysis. Nature Methods, 9(7), 676–682.

Talpasayi, E. R. S., & Bahal, M. R. (1967). Cellular differentiation in *Anabaena cylindrica*. Zeitschrift Für Pflanzenphysiologie, 56(1), 100–101.

Tel-Or, E., & Stewart, W. D. P. (1977). Photosynthetic components and activities of nitrogen-fixing isolated heterocysts of *Anabaena cylindrica*. Proceedings of the Royal Society of London. Series B, Biological Sciences, 61–86.

Thomas, J. (1970). Absence of the pigments of photosystem II of photosynthesis in heterocysts of a blue–green alga. Nature, 228(5267), 181–183.

Videau, P., Rivers, O. S., Hurd, K., Ushijima, B., Oshiro, R. T., Ende, R. J., O’Hanlon, S. M., & Cozy, L. M. (2016). The heterocyst regulatory protein HetP and its homologs modulate heterocyst commitment in *Anabaena* sp. strain PCC 7120. Proceedings of the National Academy of Sciences of the United States of America, 113(45), E6984–E6992. 10.1073/pnas.1610533113

Volgusheva, A., Kosourov, S., Lynch, F., & Allahverdiyeva, Y. (2019). Immobilized heterocysts as microbial factories for sustainable nitrogen fixation. Journal of Biotechnology, 306, 100016.

Wei, T. F., Ramasubramanian, T. S., & Golden, J. W. (1994). *Anabaena* sp. Strain PCC 7120 *ntcA* gene required for growth on nitrate and heterocyst development. Journal of Bacteriology, 176(15), 4473–4482. 10.1128/jb.176.15.4473-4482.1994

Weiss, G. L., Kieninger, A.-K., Maldener, I., Forchhammer, K., & Pilhofer, M. (2019). Structure and function of a bacterial gap junction analog. Cell, 178(2), 374–384.e15. 10.1016/j.cell.2019.05.055

Wolk, C. P., Vonshak, A., Kehoe, P., & Elhai, J. (1984). Construction of shuttle vectors capable of conjugative transfer from *Escherichia coli* to nitrogen-fixing filamentous cyanobacteria. Proceedings of the National Academy of Sciences, 81(5), 1561–1565. 10.1073/pnas.81.5.1561

Zeng, X., & Zhang, C.-C. (2022). The making of a heterocyst in cyanobacteria. Annual Review of Microbiology, 76, 597–618. 10.1146/annurev-micro-041320-093442

