## Supplementary Material with Figures S1 to S5. for "Fractionation of heterocysts and vegetative cells of multicellular cyanobacteria by flow cytometry"

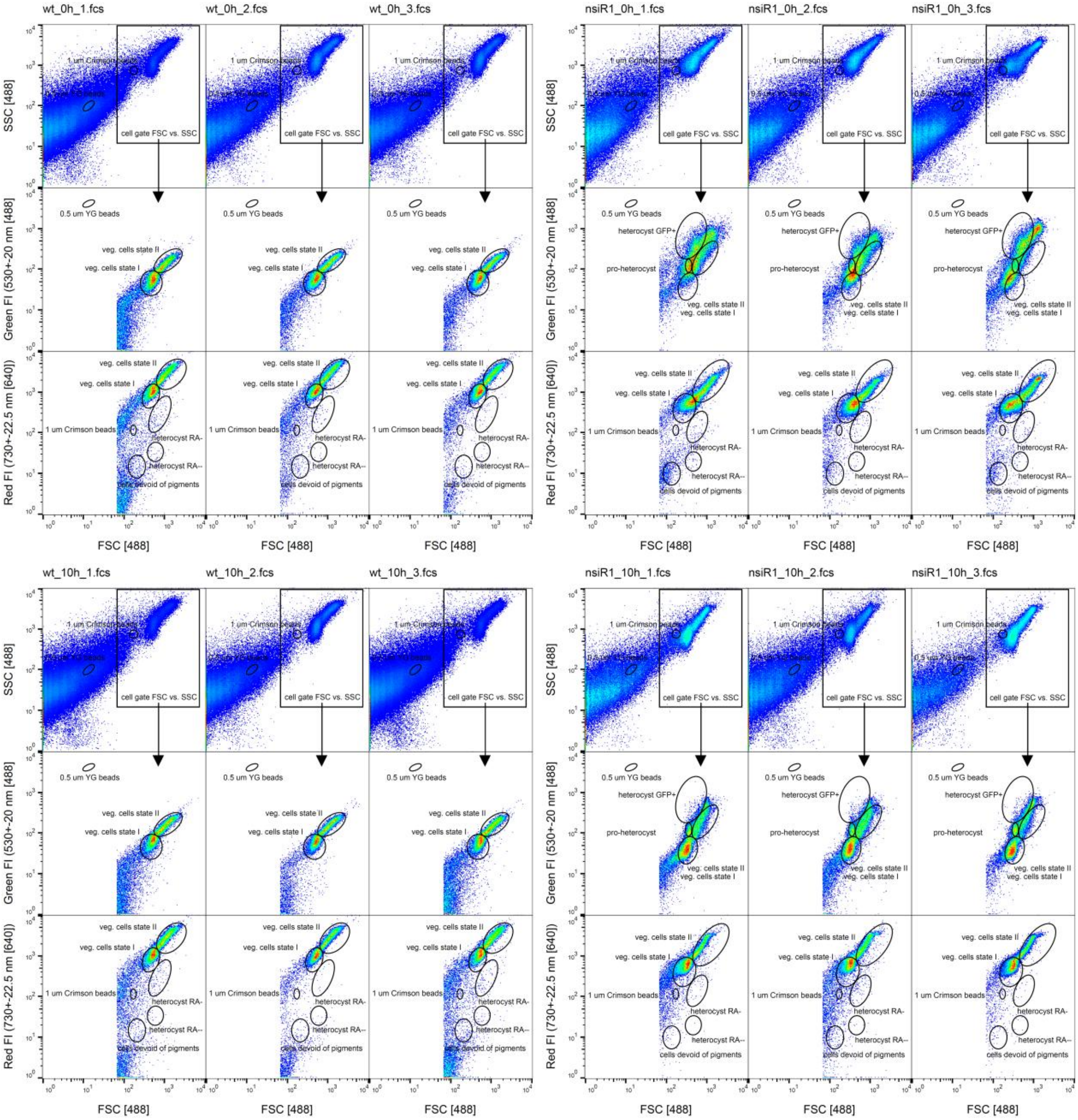


**Figure S1. Flow cytometry analysis of cell populations from wildtype (WT) and $P_{nsiR1.6}$-*gfpmut2* reporter strain in time course experiment under nitrogen starvation.**

The cells were isolated from filaments at T0 (pre-culture, just before nitrogen removal), and after 10 h of nitrogen starvation in $BG11_0$ medium. Each panel shows a 2D-plot of the SSC versus FSC in the top row, the green channel fluorescence versus FSC in the middle row, and the red channel fluorescence versus FSC in the bottom row. Only the events from the cell gate FSC vs. SSC from top row are visualized in the middle and bottom row. The vertical columns represent data from three separately cultivated replicates. This figure extends **Figure 3a**.

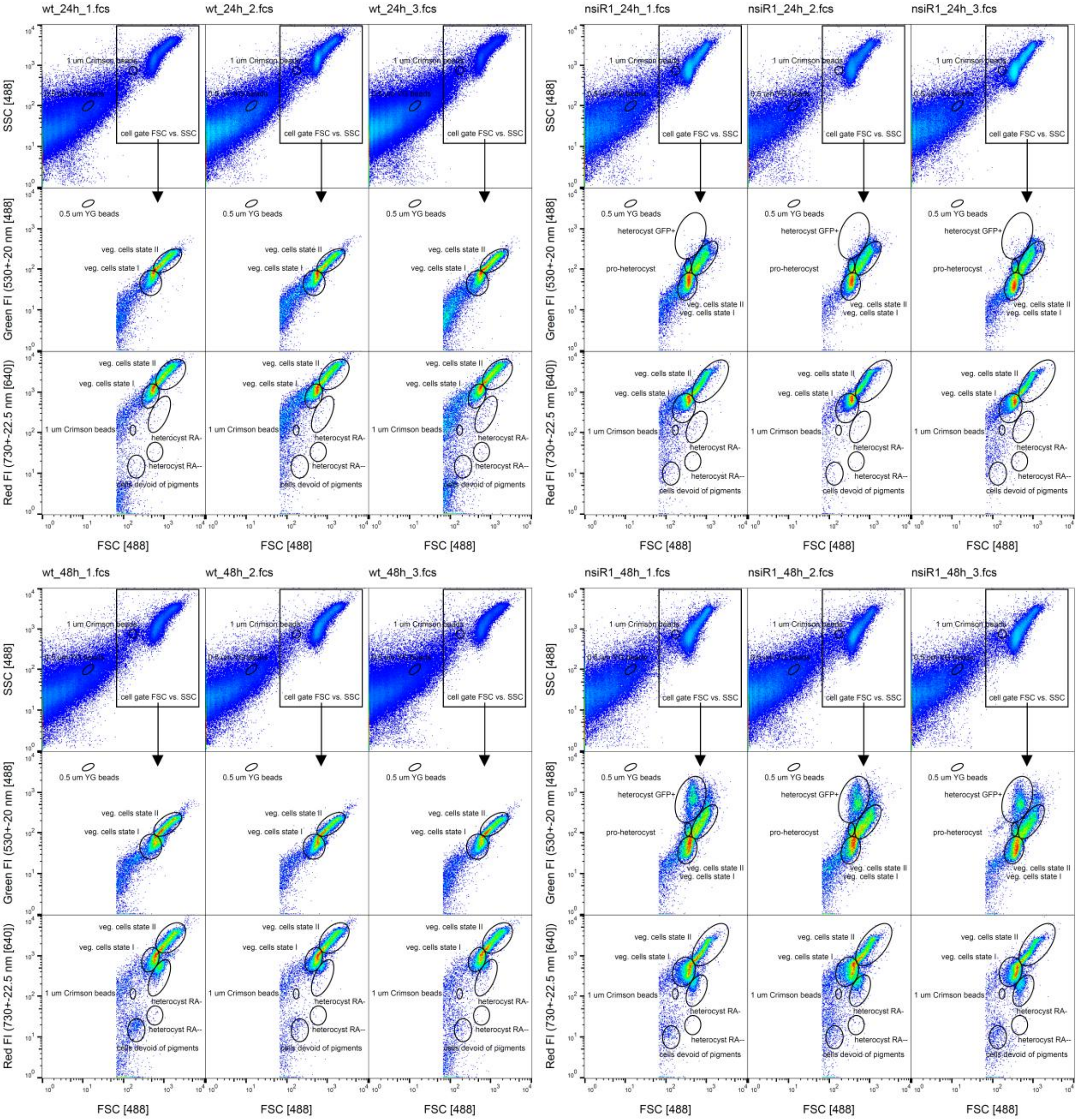


**Figure S2. Flow cytometry analysis of cell populations from wildtype (WT) and $P_{nsiR1.6}$-*gfpmut2* reporter strain in time course experiment under nitrogen starvation.**

The cells were isolated from filaments at 24 h and 48 h of nitrogen starvation in $BG11_0$ medium. Each panel shows a 2D-plot of the SSC versus FSC in the top row, the green channel fluorescence versus FSC in the middle row, and the red channel fluorescence versus FSC in the bottom row. Only the events from the cell gate FSC vs. SSC from top row are visualized in the middle and bottom row. The vertical columns represent data from three separately cultivated replicates. This figure extends **Figure 3a**.

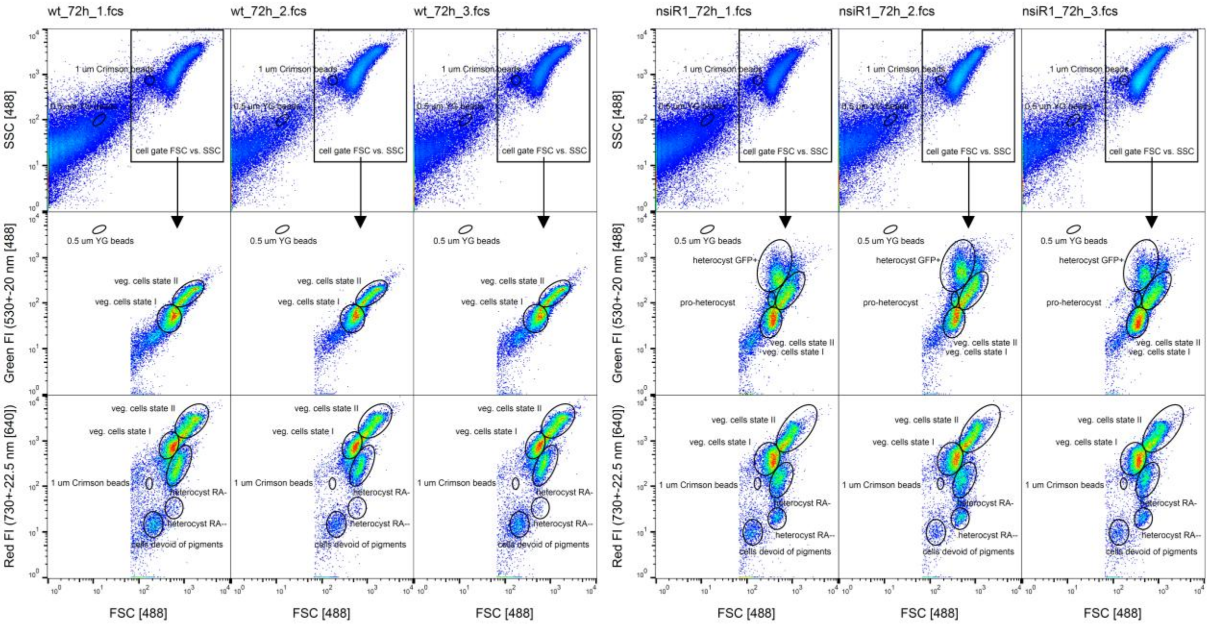


**Figure S3. Flow cytometry analysis of cell populations from wildtype (WT) and $P_{nsiR1.6}$-*gfpmut2* reporter strain in time course experiment under nitrogen starvation.**

The cells were isolated from filaments at 72 h of nitrogen starvation in $BG11_0$ medium. SSC versus FSC is shown in the top row, the green channel fluorescence versus FSC in the middle row, and the red channel fluorescence versus FSC in the bottom row. Only the events from the cell gate FSC vs. SSC from top row are visualized in the middle and bottom row. The vertical columns represent data from three separately cultivated replicates. This figure extends **Figure 3a**.

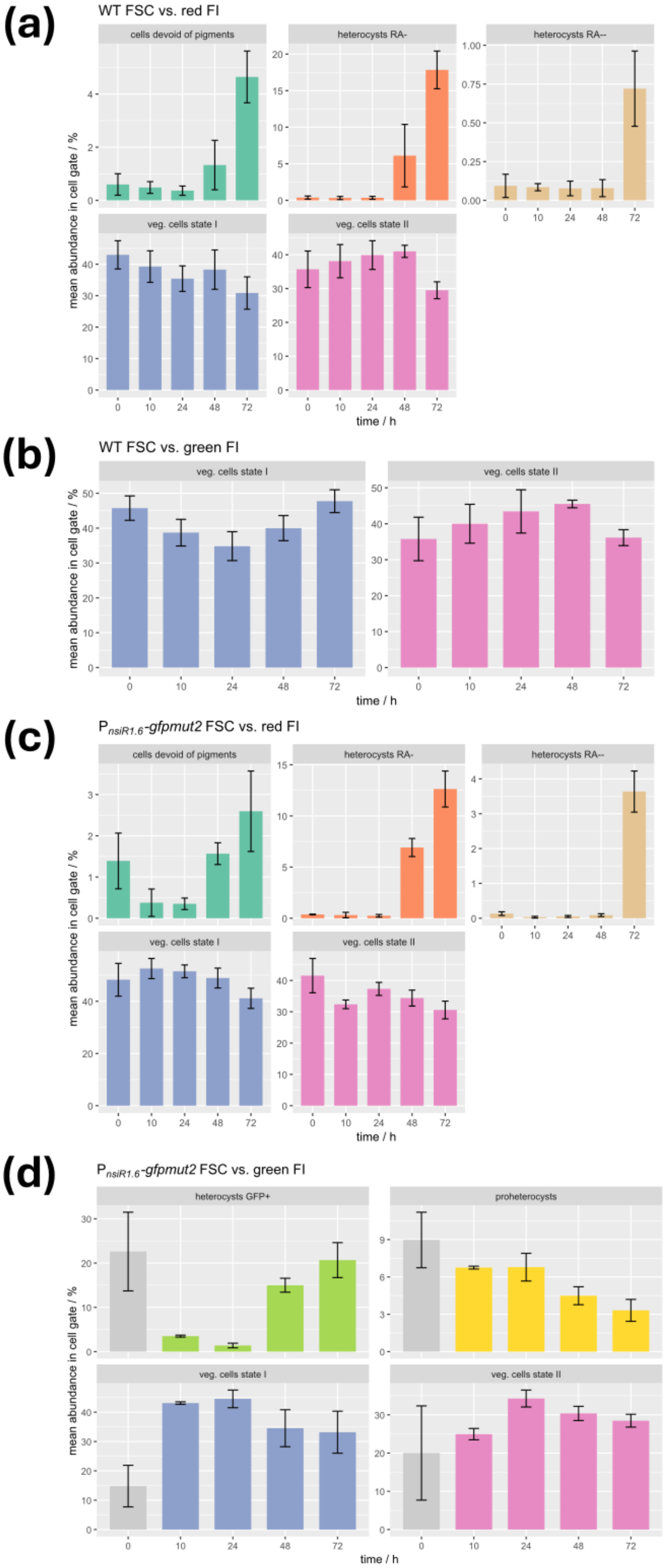



**Figure S4. Abundancies of cell populations from the WT and $P_{nsiR1.6}$-*gfpmut2* strain at 0, 10, 24, 48 and 72 h of nitrogen deprivation.**

**(a)** Forward scatter (FSC) for WT cell populations in the red channel. **(b)** Abundancies (FSC) of WT subpopulations in the green channel. **(c)** Forward scatter (FSC) of $P_{nsiR1.6}$-

*gfpmut2* cell populations in the red channel. **(d)** Abundancies (FSC) of $P_{nsiR1.6}$-*gfpmut2* subpopulations in the green channel.

Abundancies are given as means of three replicates and in relation to the cell gate. Error bars: standard deviation. This figure extends **Figure 3b, c**

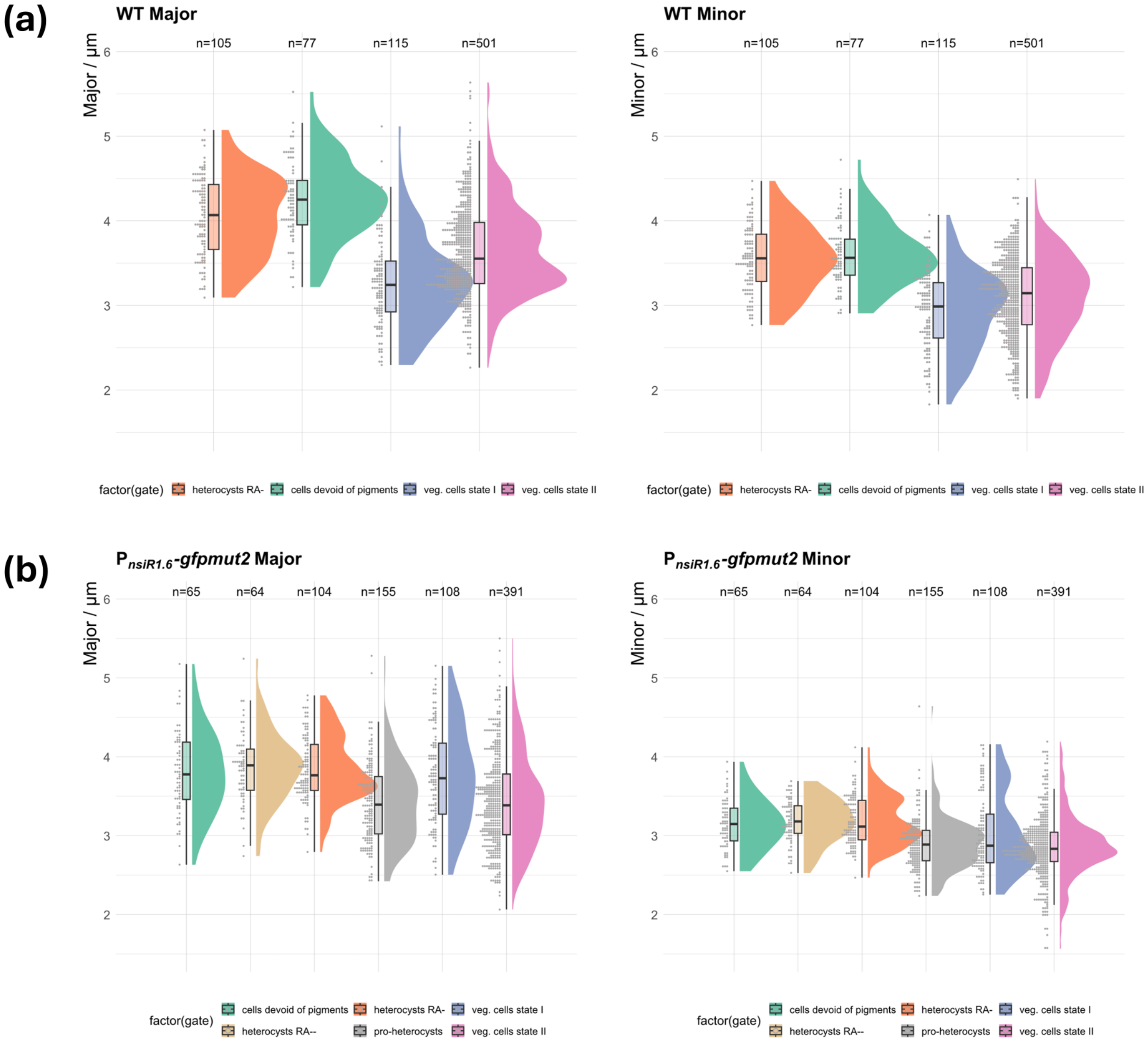


**Figure S5. Cell size distribution of subpopulations of WT and $P_{nsiR1.6}$-*gfpmut2* strains subpopulations as determined by microscopy.**

**(a)** Major and minor axes lengths of fitted ellipses for cells of the WT subpopulations.

**(b)** Major and minor axes lengths of fitted ellipses for cells of the $P_{nsiR1.6}$-*gfpmut2* subpopulations. Sample sizes are indicated above their respective raincloud plots. This figure extends **Table 1**.
